# Shared and distinct encoding across oculomotor functions in mouse superior colliculus

**DOI:** 10.64898/2026.11.30.770327

**Authors:** Anna Buteau, Joshua B. Hunt, Natalie Fisher, Lily Ferguson, Crystal Minjarez, Madison Helsel, Wallace R. Williamson, Laureline Logiaco, Alon Poleg-Polsky, Gidon Felsen

**Affiliations:** Department of Physiology and Biophysics, University of Colorado Anschutz Medical Campus; Neuroscience Graduate Program, University of Colorado Anschutz Medical Campus; NeuroTechnology Center, University of Colorado Anschutz Medical Campus

**Author notes:** Corresponding authors: Gidon Felsen, Alon Poleg-Polsky, Department of Physiology and Biophysics University of Colorado School of Medicine, 12800 E. 19th Ave., Mail Stop 8307, Aurora, CO 80045, USA. The authors declare no competing interests.

## Abstract

Efficiently navigating dynamic visual environments is a conserved function that requires species-specific coordination of a common repertoire of eye, head and body movements. The extent to which the neural bases of eye movements are conserved across species is not well understood. To address this gap, we recorded premotor neurons in the mouse superior colliculus (SC), a structure critical for orienting movements, using a paradigm that elicits smooth tracking eye movements and saccades with a range of features. We found that premotor SC neurons exhibit mixed encoding of upcoming saccade direction, amplitude, and start and end positions, with amplitude and end position uniquely encoded most frequently. In a subset of neurons, we found that eye position encoding independent of saccades could account for saccade start and end position encoding, while in other neurons such positional coding was specific to saccades. Inactivating deep SC resulted in direction-dependent changes in saccade frequency and eye position during and independent of saccades, consistent with the electrophysiology results. Our results suggest that distinct subpopulations of premotor SC neurons encode amplitude and end position, with the latter partially explainable by extrasaccadic tuning, revealing a novel representational logic in the SC for orienting eye movements.

**IMPACT STATEMENT:** This study reveals a novel logic for specifying the oculomotor program, advancing our understanding of how the brain generates a diverse repertoire of conserved eye movements critical for survival.

## INTRODUCTION

Animals across species use an active vision strategy to process visual information while moving through their environment (Schroeder et al., 2010; Zhu et al., 2022; Skyberg and Niell, 2024). Eye movements play a crucial role in active vision by rapidly directing the eyes to visual goals, tracking moving objects, and resetting head-eye alignment during navigation (Land, 1999; Zhu et al., 2022; Yarbus, 2013). Recent decades have seen substantial progress in dissecting the neural basis of eye movements (Schiller and Koerner, 1971; Wurtz and Goldberg, 1972; Sparks, 1978; Lee et al., 1988; Munoz and Wurtz, 1993; Lisberger et al., 1994; Krauzlis et al., 1997; Thier and Ilg, 2005; Hafed et al., 2008; Gandhi and Katnani, 2011; Johnston et al., 2026) and have identified the deeper layers of the superior colliculus (SC), a highly conserved midbrain structure central to visually guided behavior, as a critical node in the oculomotor network (Sparks, 1978, 1988; McIlwain, 1986; Munoz and Wurtz, 1993; Matsuo et al., 2004; Sharp et al., 2025) across a wide range of movements, including saccades, smooth pursuit, fixation and vergence (Munoz and Wurtz, 1993; Krauzlis et al., 1997; Bergeron and Guitton, 2000; Choi and Guitton, 2006; Hafed et al., 2008; Van Horn et al., 2013). However, the preponderance of studies on SC oculomotor function have focused on SC activity in primates or cats trained to make stereotyped goal-directed saccades from a single central starting position to foveate an eccentric target, in which saccade amplitude and end position are strongly correlated (Sparks, 1978; Lee et al., 1988; Anderson et al., 1998; Frens and Van Opstal, 1998; Matsuo et al., 2004; Ayar et al., 2023; Baumann et al., 2023; Heusser et al., 2026). These studies leave open questions about how SC activity encodes the diverse ensemble of naturally occurring eye movements, including resetting saccades and slow tracking eye movements, as well as the extent to which the neural control of eye movements is conserved across species, particularly those more reliant on non-visual senses to guide behavior.

Mice are an emerging model for examining oculomotor function and active vision (Meyer et al., 2020; Zahler et al., 2021, 2023; Ambrad Giovannetti and Rancz, 2024; Skyberg and Niell, 2024; Sharp et al., 2025), complementing foundational studies in primates and cats. Mice use vision in concert with other senses to guide behavior (Hoy et al., 2016; Meyer et al., 2020; Skyberg and Niell, 2024; Sidikpramana et al., 2026) and make frequent resetting saccades coordinated with goal-directed orienting head movements during navigation (Meyer et al., 2020; Skyberg and Niell, 2024; Sharp et al., 2025; Sidikpramana et al., 2026). Thus, despite differences in how foveate and afoveate species (e.g., primates and mice, respectively) use eye and head movements to gather visual information, natural behavior across species engages a similar oculomotor repertoire. Given that the mouse deep SC exhibits a similar topographic representation of spatial movement targets as in primates and cats (Gandhi and Katnani, 2011; Wang et al., 2015; Zahler et al., 2021, 2023) and the accessibility of the mouse to genetic and molecular tools to reveal neural circuitry, the mouse is a powerful model for interrogating the neural basis of conserved oculomotor function.

To examine how premotor SC neurons encode eye movements across the natural repertoire, we leveraged a paradigm that elicits tracking movements and a diverse ensemble of saccadic eye movements in mice. We found that inactivating deep SC disrupted eye movements. Extracellular recordings revealed that many premotor SC neurons display mixed selectivity for saccade direction, amplitude, start position, and end position, with distinct subpopulations uniquely encoding amplitude and end position. In a subset of saccade-related premotor neurons, activity could be explained by extrasaccadic eye position tuning, and in another subset, saccade features were encoded independent of extrasaccadic tuning. Overall, these results are consistent with a critical role for the deep SC in the orienting eye movements required by natural behavior.

## RESULTS

### Silencing SC disrupts saccades

To begin studying how the SC encodes saccade features, we first examined whether SC activity is required for executing the resetting saccades common in natural behavior. We head-fixed mice in an immersive visual area and presented a low contrast, full-field horizontally drifting sinusoidal grating (contrast = 40%, spatial frequency = 0.2 cycles/°, velocity = 12°/s; Fig. 1A; Hunt et al., 2025). This visual stimulus leverages the optokinetic reflex (OKR) to reliably elicit tracking eye movements (i.e., OKR slow phase) followed by resetting saccades in the opposite direction to realign the eyes and head (i.e., OKR fast phase). Following a 30 minute “baseline period,” we then unilaterally inactivated the deep SC with local muscimol infusion and repeated this experiment (“test period;” Fig. 1B, C).

**Fig. 1.**
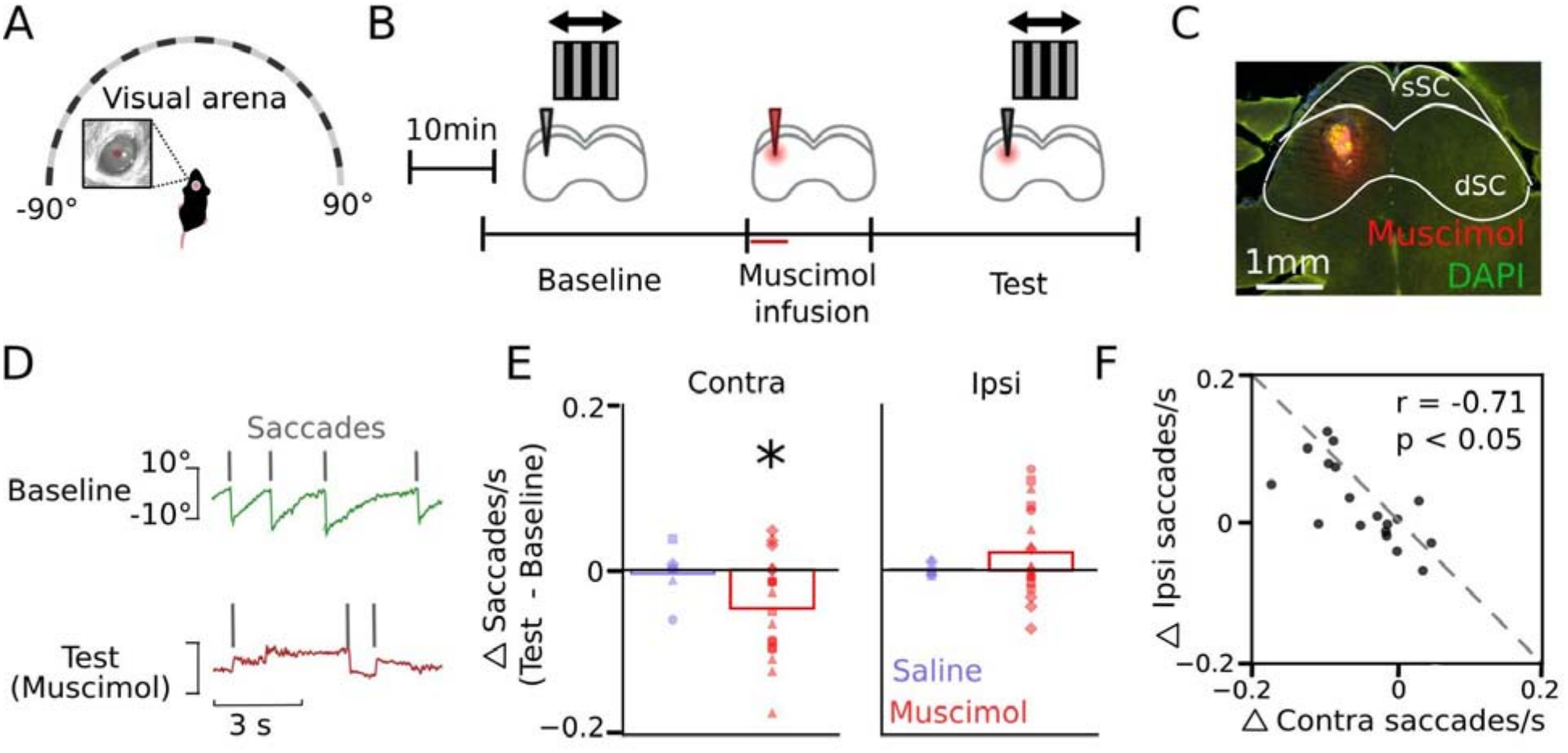
Inactivating deep SC affects saccade frequency in a direction dependent way. **A.** Schematic showing experimental setup. Head-fixed mice viewed drifting gratings projected onto a dome while eye movements were monitored using high-speed cameras. **B.** Experimental timeline. Baseline eye movements were recorded during 30 minutes of visual stimulation with drifting gratings alternating between leftward and rightward motion. Following unilateral muscimol or saline infusion (red bar), eye movements were recorded during a second, identical test period. **C.** Histological verification of muscimol delivery to deep SC. **D.** Example eye traces before and after muscimol infusion. **E.** Change from baseline in saccade frequency following muscimol or saline infusion. Each symbol represents a session; bars indicate means across sessions and mice. *, p < 0.05, one-tailed t-test comparing group means to zero. N_muscimol sessions_ = 18, N_saline sessions_ = 6, N_mice_ = 4. **F.** Relationship between changes in contraversive and ipsiversive saccade frequencies following muscimol infusion within each session. Each symbol represents a session.

We estimated eye position with DeepLabCut (Mathis et al., 2018) and extracted saccades (see Methods) during the baseline and test periods, and noticed a change in saccade frequency following SC inactivation (Fig. 1D). To quantify this effect, within each session we subtracted saccade frequency in the baseline period (μ = 0.08 ± 0.05 saccades/s) from the test period, separately for saccades contraversive and ipsiversive to the inactivated SC. We found that inactivation resulted in a significant reduction in contraversive saccade frequency compared to control sessions in which we delivered saline during the test period (Fig. 1E, t(17) = 7.02, p < 0.05). We also observed a trend of increased ipsiversive saccade frequency. When we plotted the change in frequency for ipsiversive vs. contraversive saccades, we found a significant negative correlation across sessions (Fig. 1F; r(16) = -0.71, p < 0.05), such that sessions with fewer contraversive saccades had more ipsiversive saccades, consistent with competitive interactions between the two SCs (Munoz and Istvan, 1998; Munoz and Fecteau, 2002; Takahashi et al., 2010; Essig et al., 2021; Thomas et al., 2023). These results suggest that SC activity is required for normal contraversive resetting saccades, similar to its established role in goal-directed saccades (Hikosaka and Wurtz, 1985; Lee et al., 1988).

### Functional identification of premotor SC units

We next investigated saccade-related SC activity by recording along the dorsoventral axis of the SC with a Neuropixels electrode (Fig. 2A) in mice performing a variant of the eye-movement paradigm in which visual probes (transient full-field increases in the contrast of the drifting grating) were presented every 0.5-1 s (see Methods). Examining how spiking activity related to visual probes and saccades allowed us to classify single units as premotor, visual, or visuomotor (see Methods), consistent with previous reports (Humphrey, 1968; Schiller and Koerner, 1971). Premotor units were identified as those exhibiting statistically significant modulation of firing rate in a 300 ms window immediately preceding saccade initiation (the “pre-saccade epoch”; Fig. 2B, left), visual units exhibited a detectable response in the 1 s window following the visual probe (Fig. 2B, right), and visuomotor units exhibited both a pre-saccade and post-probe response (Fig. 2B). We applied additional spike-sorting quality metrics and anatomical criteria to the resulting set of units (see Methods), leaving us with a final set of 816 well-isolated SC single units, obtained from 13 sessions and 10 animals (Fig. 2C).

**Fig. 2.**
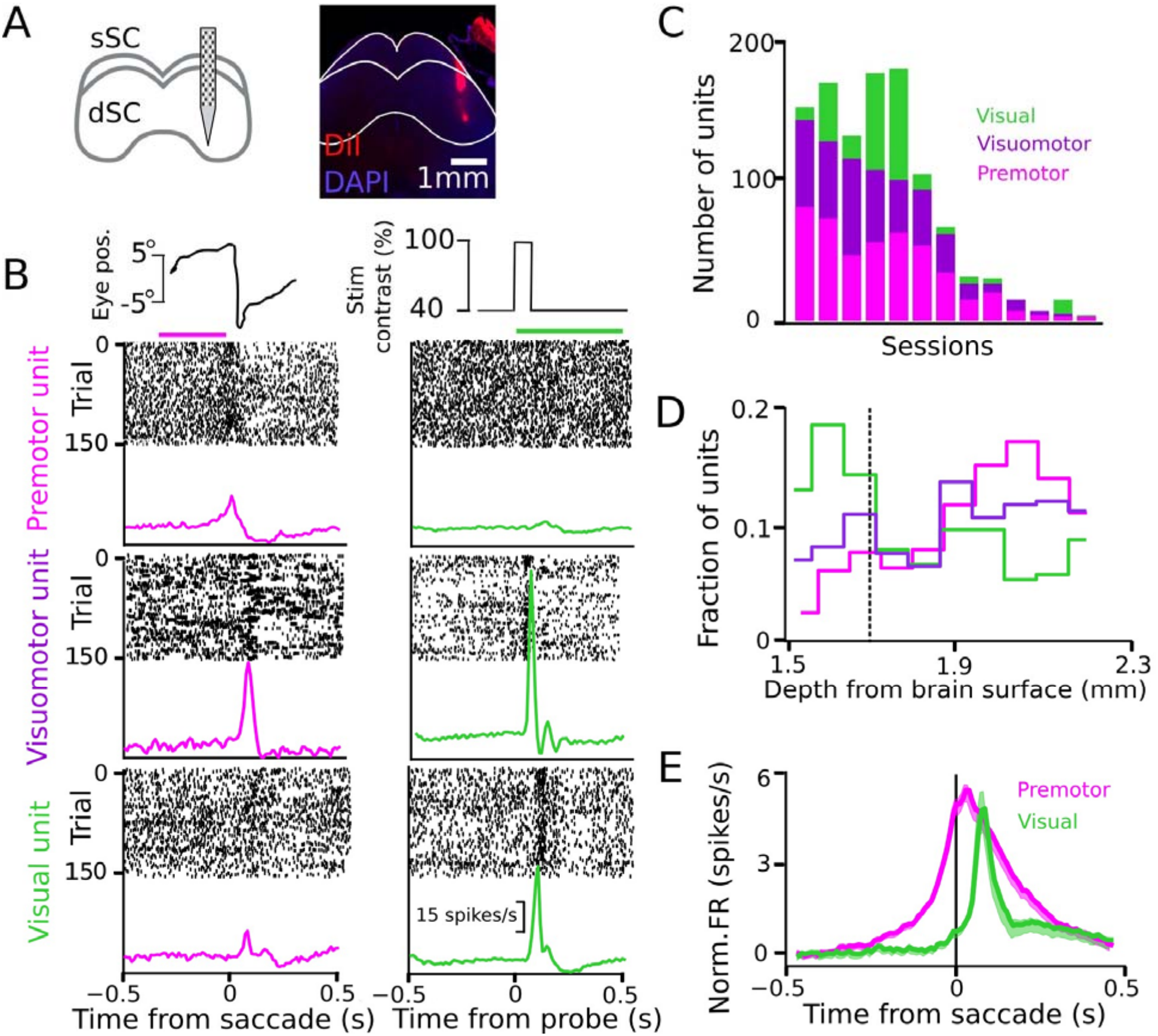
Extracellular recordings and functional identification of premotor units. **A.** Schematic (left) and histology (right) showing the Neuropixels electrode trajectory for electrophysiology experiments. **B.** Rasters and peri-event time histograms for representative units aligned to saccade (left) and visual stimulus (right). Top row shows example of saccade (left) and schematic of visual probe (right). Pink and green bars show the pre-saccade visual epochs, respectively, used for functionally identifying units. **C.** Number of units of each type per session after quality control filtering. N_sessions_ = 13, N_mice_ = 10. **D.** Estimated recording depth by unit type. Black line shows estimated boundary between deep and superficial SC. **E.** Peri-saccade time histogram of average normalized activity within each type. Visuomotor units are considered premotor here and for all following analyses. Firing rates were normalized by subtracting average activity during baseline (-0.5 to -0.4 s) and smoothing was performed using a kernel density estimate (here and in subsequent peri-event time histograms).

Units spanned the dorsal-ventral (DV) axis of the SC, and unit position along the DV axis depended on unit type (Fig. 2D, *t_premotor vs visual_*(687) = 8.70, *p* < 0.01, *t_premotor vs visuomotor_*(814) = 3.84, *p* < 0.01, *t_visuomotor vs visual_*(601) = 5.05, *p* < 0.01). Premotor units were found at all depths but were more likely to be observed at deeper locations, consistent with previous reports (González-Rueda et al., 2024), whereas visual SC units were more likely to be observed superficially. The firing rates of premotor and visuomotor units (which we consider “premotor” for subsequent analyses) exhibited a build up (i.e., “ramping”) prior to the saccade (Fig. 2E), consistent with descriptions of single-unit activity in seminal studies of premotor SC neurons in nonhuman primates (Schiller and Koerner, 1971; Wurtz and Goldberg, 1971, 1972). This dataset allowed us to examine how single-unit activity relates to individual features of saccades, focusing on premotor unit activity during the pre-saccade epoch.

### Premotor units display saccade direction preference prior to saccade initiation

Given the direction-dependent effects of our SC inactivation experiments (Fig. 1E, F) and the known role of the SC in initiating contraversive orienting movements (Gandhi and Katnani, 2011), we first asked whether premotor units encode information about the direction of upcoming resetting saccades. We quantified direction preference of each unit based on its firing rate in the pre-saccade epoch as (*FR_ipsi_* -*FR_contra_*) / (*FR_ipsi_*+ *FR_contra_*), which ranged from -1 (strongly prefers contraversive) to 1 (strongly prefers ipsiversive). We found that a slight majority of premotor units had a significant saccade direction preference (382/699; Fig. 3A, B), with no bias towards contraversive or ipsiversive saccades (χ²(1, *N*=699) = 0.37, p = 0.54). Additionally, pre-saccade direction preference was sustained during the 300 ms following saccade initiation (Fig. 3C, r (693) = 0.65, p < 0.05, Pearson-R).

**Fig. 3.**
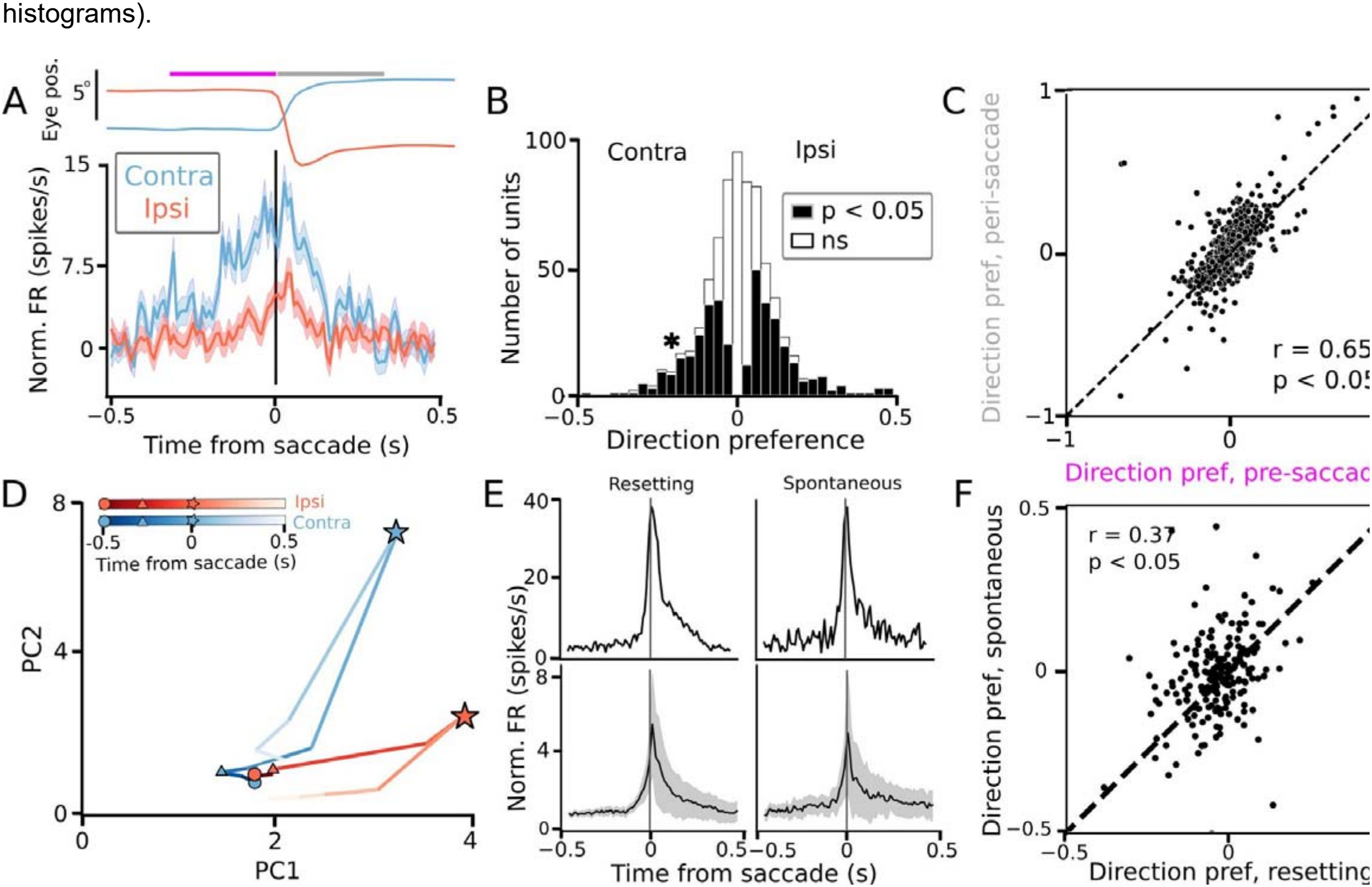
Premotor unit activity reflects upcoming saccade direction. **A.** Peri-saccade time histograms for an example unit for contraversive and ipsiversive saccades. Top, mean eye position and epochs (magenta, pre-saccade; gray, peri-saccade). **B.** Distribution of direction preferences for premotor units in the pre-saccade epoch, calculated as (mean FR_ipsi_ -mean FR_contra_) / (mean FR_ipsi_ + mean FR_contra_). Statistical significance was calculated with a permutation test with a threshold of p < 0.05. N_units_ = 699. **C.** Direction preference in the pre-saccade epoch plotted against direction preference in the peri-saccade epoch (0 -300ms following saccade initiation). N_units_ = 693. **D.** Population activity trajectories projected onto the first two principal components for contraversive and ipsiversive saccades in a representative recording session. Trajectories span 500 ms before to 500 ms after saccade initiation. Circles, 500 ms before saccade initiation; triangles, beginning of the pre-saccade epoch; stars, saccade initiation. **E.** Average firing rate for an example unit (top) and all premotor units (bottom) from resetting saccade initiation (left) and spontaneous saccade initiation (occurring in absence of drifting grating) (right). **F.** Pre-saccade direction preferences for resetting saccades plotted against spontaneous saccades. Only units recorded during at least 25 saccades of each type in both directions were included. N_units_ = 198.

We then examined how population trajectories depended on saccade direction. For a representative session, we performed principal components analysis (PCA) on the population activity during the 1000 ms window around the saccade and projected the population activity onto the first two principal components (PCs), separately for contraversive and ipsiversive saccades. We observed that the trajectories occupied a similar location in PC space 500 ms prior to the saccade (filled circles) but quickly diverged during the pre-saccade epoch (filled triangles), so that by saccade initiation (filled stars), they were quasi-orthogonal to each other in the subspace defined by the first two PCs (Fig. 3D). Shortly after saccade initiation, the trajectories returned to their original location. This divergence of trajectories suggests that population activity distinguishes the direction of the saccade building up to saccade initiation.

We next examined whether direction preference is specific to resetting saccades by comparing neural activity (Fig. 3E) and pre-saccade direction preference (Fig. 3F) between resetting and spontaneous saccades (defined as occurring in the absence of the drifting grating). We found that premotor units exhibited similar activity profiles for resetting and spontaneous saccades (Fig. 3E), and direction preference was correlated across saccade types (Fig. 3F, r(196) = 0.37, p < 0.05). Together, these analyses suggest that premotor neuron activity depends on saccade direction at the single-unit- and population-level and generalizes across saccade types.

### Single premotor units exhibit mixed selectivity for saccade features

Accurate saccades require the specification of additional features beyond direction. We therefore sought to determine whether single-unit activity in the pre-saccade epoch represents saccade amplitude, start position, and end position. We first visualized activity with respect to all features by color-mapping the firing rate on each trial plotted as a function of start and end position (Fig. 4A). This rich representation conveys the full distribution of saccade start positions, end positions and amplitudes – defined as the difference between start and end position – and reveals how firing rate depends on each feature. For example, if firing rate depends only on saccade end position, we would observe the strongest responses in a horizontal band around the preferred end position, while if firing rate depends only on saccade amplitude, we would observe the strongest responses in a diagonal band around the preferred amplitude (Fig. 4A, icons). As shown by the example unit in Fig. 4A, we typically observed more complicated response profiles not captured by these icons, suggesting mixed feature selectivity.

**Fig. 4.**
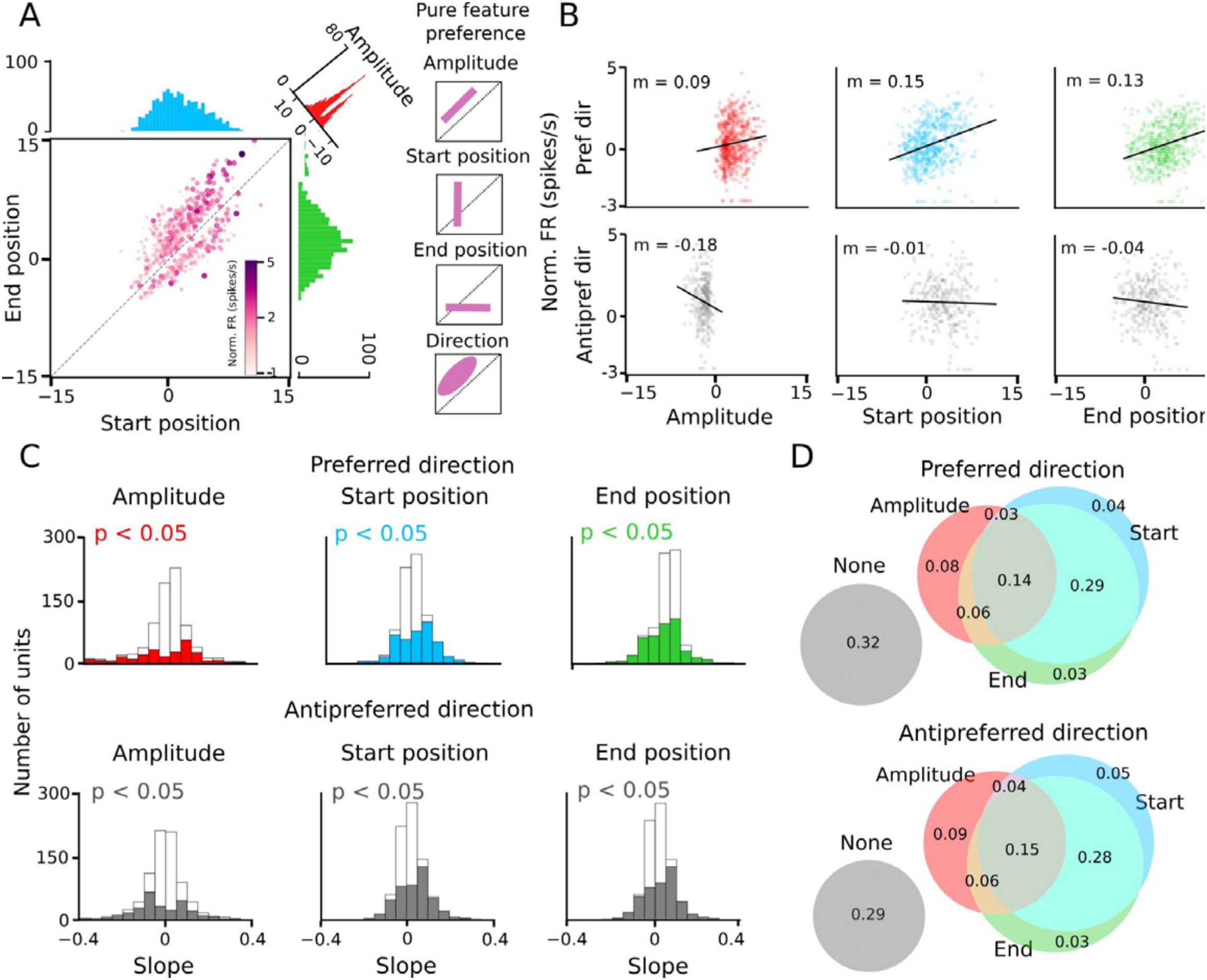
Premotor SC neurons exhibit mixed representations of saccade features. **A.** Relationship between saccade features and firing rate for a representative premotor unit. Left, Each symbol represents the features of one saccade. Color and size of symbol correspond to the firing rate preceding that saccade. Right, schematics depict scatters for hypothetical units with firing rate dependent only on a single feature. **B.** Normalized firing rate plotted as a function of each saccade feature with best-fit line, separately for saccades in the preferred (colored) and antipreferred (grey) direction, for the same example unit as in A. Each symbol represents one saccade. **C.** Distributions of linear fit slopes for saccade features in the preferred (upper) and antipreferred (lower) direction. Significance was calculated with a permutation test. N_units_ = 794. **D.** Venn diagram showing overlap between units with pre-saccade activity dependent on each saccade feature, for both directions.

To quantify feature selectivity, we examined how firing rate depended on each feature, separately for saccades in the preferred and antipreferred direction of the unit, by calculating the slope of the linear fit to the normalized firing rate plotted against the feature value (Fig. 4B). Data from this example unit (same as in Fig. 4A) illustrate two key points: First, units appear tuned to multiple features. Second, feature tuning can differ dramatically for saccades in the preferred (Fig. 4B, colors) and antipreferred (Fig. 4B, gray) directions. Indeed, across the population, the activity of many premotor units depended on amplitude, start position, and/or end position, for saccades in the preferred and antipreferred directions (Fig. 4C, p < 0.05, permutation test). Finally, to determine the extent to which individual units exhibit associations with multiple saccade features, we quantified the prevalence of units with pre-saccade activity exhibiting a significant dependence on multiple features (Fig. 4D). The majority of units exhibited mixed selectivity, with far more units depending on start and end position than amplitude and little overall difference between the preferred and antipreferred directions. We obtained similar results with a multivariate regression with only amplitude and end position as predictors of pre-saccade epoch firing rate: end position was the only significant predictor (324/794) much more frequently than amplitude (22/794), and for a subset of units both predictors were significant (49/794). Taken together, these results suggest that premotor neurons represent several features of saccades and frequently exhibit mixed selectivity.

### Representation of saccade features can be partially explained by extrasaccadic eye position tuning

Thus far we have exclusively examined how neural activity relates to features of saccades. However, given that our experimental paradigm also elicits tracking eye movements during which gaze spans a wide range of visual angles, we wondered whether neural activity might also be explained by eye position. To study such “extrasaccadic” activity, we examined how activity recorded during extrasaccadic epochs, temporally distinct from the pre-saccade epoch and saccades themselves (Fig. 5A, yellow, see Methods), depended on eye position (Fig. 5B). We quantified this dependence on extrasaccadic position across the population as we did for saccade start and end position and found that the majority of units displayed a significant dependence on extrasaccadic position (Fig. 5C, 531/789 premotor SC units).

**Fig. 5.**
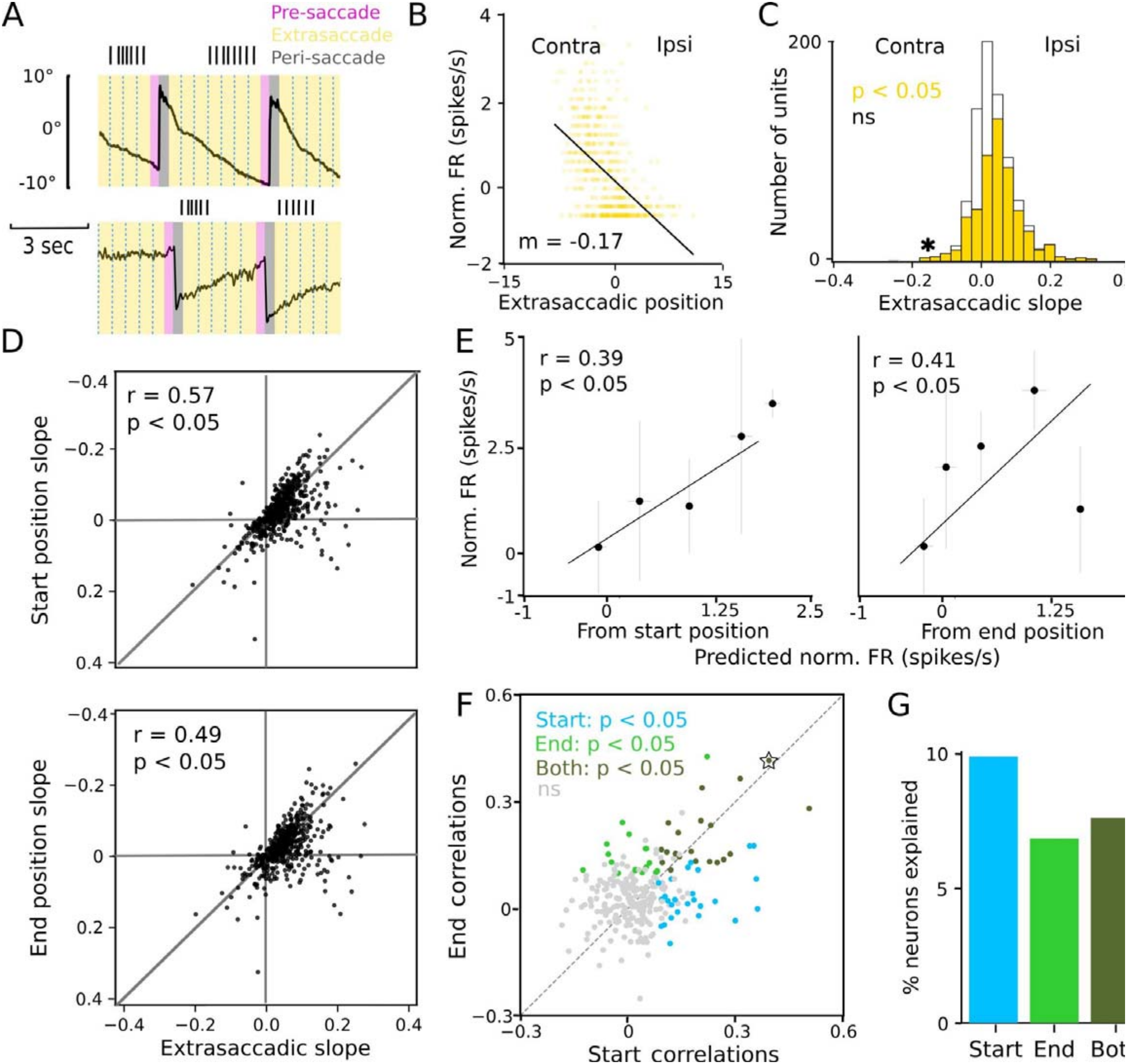
Representation of saccade features can be partially explained by extrasaccadic eye position tuning. **A.** Schematic illustrating identification of extrasaccadic eye positions, which fall at the center of 600-msec extrasaccadic epochs. Spike trains depict the expected activity of a neuron tuned to negative (contraversive) eye positions, similar to the example shown in B. **B.** Normalized firing rate plotted as a function of extrasaccadic eye position with best-fit line. **C.** Distribution of slopes of best-fit lines, as in B, for all premotor units. Statistical significance was determined with a permutation test. N_units_ = 789. **D.** Relationship between dependence of activity on extrasaccadic position (as in B) and on preferred direction saccade start (upper) and end (lower) position (as in Fig. 4C). Each symbol shows 1 unit. N_units_ = 531. **E.** For an example unit, actual binned normalized firing rate plotted against predicted normalized firing rate. Error bars, ∓ standard deviation of bins. Line shows best linear fit. **F.** Summary of the correlation coefficients for all units. N_units_ = 114. **G.** Fraction of units with pre-saccade activity significantly predicted by extrasaccadic activity matched to start and/or end position.

Across the set of premotor SC units we sampled, the dependence of firing rate on extrasaccadic eye position appeared qualitatively similar to the dependence on saccade start and end position (Fig. 4C), which made us wonder whether these eye position preferences were correlated within units. To examine this possibility, for each unit with a significant dependence on extrasaccadic position, we plotted saccade start and end position slopes in the preferred direction against extrasaccadic position slopes and found that they were significantly correlated (Fig. 5D, r(529) = 0.57 for start and r(529) = 0.49 for end position, p < 0.05). This result suggests that saccade-related positional tuning is similar to extrasaccadic eye position tuning, and raises the possibility that the former arises from the latter.

To directly test this possibility, for each tuned unit we examined how well its actual firing rate in the pre-saccade epoch could be predicted by its extrasaccadic position tuning given the start position of each saccade (see Methods; Fig. 5E, left). We then repeated this calculation but used the end, rather than start, position of each saccade (Fig. 5E, right). For this example unit, we were able to predict pre-saccade activity reasonably well from extrasaccadic tuning to the start position (r(112) = 0.39, p < 0.05) and end position (r(112) = 0.41, p < 0.05). When we plotted these “start” and “end” correlations against each other for all units with significant slopes for start, end, and extrasaccadic position, we found that for a subset of units, pre-saccade activity could be predicted from extrasaccadic tuning (Fig. 5F & G, colored dots), but for the majority of units it could not (Fig. 5F & G, gray dots). We conclude that the start and end position preference of some premotor neurons can be explained by extrasaccadic position tuning, but most premotor neurons uniquely encode positions in the context of saccades.

### Effects of SC inactivation on saccades can be partially explained by extrasaccadic effects

Given our finding that premotor SC neurons represent saccades in a manner partially explained by extrasaccadic eye position tuning (Fig. 5), we revisited our unilateral SC inactivation results (Fig. 1) to examine whether inactivation also produced changes in extrasaccadic eye position. To address this question, we quantified baseline-relative changes in extrasaccadic eye position following muscimol delivery. For the example session shown in Fig. 6A, the distribution of baseline-relative extrasaccadic eye positions exhibited an ipsilateral positional bias in extrasaccadic eye position following unilateral SC inactivation. Across all sessions and mice, the absolute value of baseline-relative shifts was consistently higher following unilateral muscimol infusion when compared to control experiments in which saline was infused into the SC instead of muscimol (Fig. 6B, t(22) = 2.19, p < 0.05), demonstrating that shifts result from inactivation and not a drift in eye position over the course of the session.

**Fig. 6.**
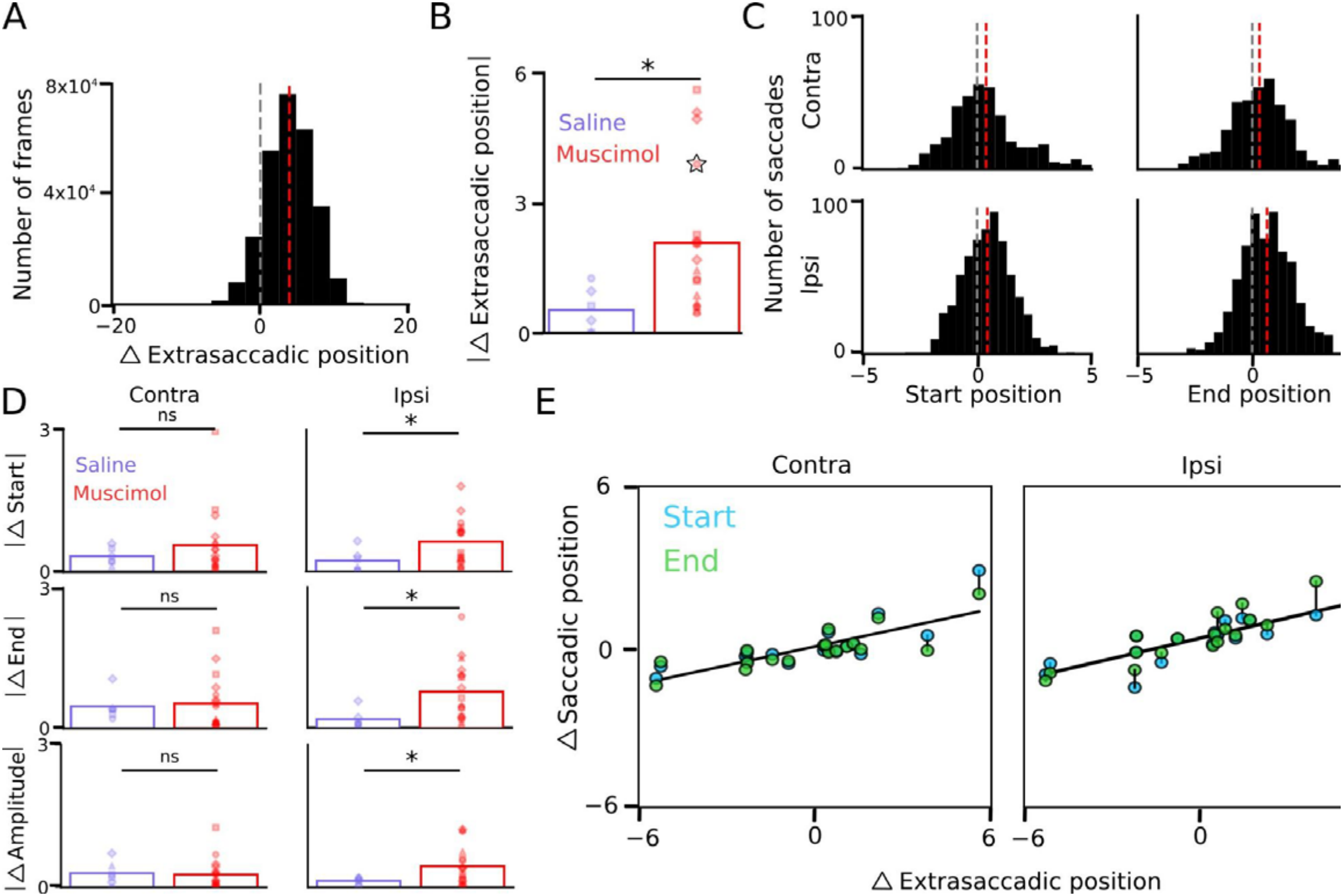
Effects of SC inactivation on saccades can be partially explained by extrasaccadic effects. **A.** Distribution of extrasaccadic eye positions following muscimol infusion relative to the mean eye position in the baseline period. Red line shows the mean change. **B.** Magnitude of mean extrasaccadic position changes for saline and muscimol sessions. Each symbol shows 1 session; bars show means across mice and sessions. Starred symbol shows session in A. N_muscimol sessions_ = 18, N_saline sessions_ = 6, N_mice_ = 4. **C.** Distribution of start (left) and end (right) position changes following muscimol infusion for contraversive (upper) and ipsiversive (lower) saccades relative to means during baseline for an example mouse. Red line shows the mean change across saccades. **D.** Magnitude of mean changes from baseline in saccade features following saline or muscimol infusion. Each symbol shows 1 session; bars show means across mice and sessions. Significance assessed using Welch’s t-test (p < 0.05). **E.** Changes in mean saccade start and end position as a function of change in mean extrasaccadic position, separately for contraversive and ipsiversive saccades, for each muscimol session. Each pair of connected symbols shows 1 session. Best-fit line is shown.

We next examined whether unilateral SC inactivation produced similar shifts in saccade start and end positions. We again found shifts in the absolute values of saccade start and end positions compared to baseline, with the results across mice and sessions appearing similar to the extrasaccadic eye position shifts (Fig. 6C & D). While the magnitudes and directions of the shifts varied across sessions, we found that start and end position shifts in each session were correlated with the extrasaccadic positional shift (Fig. 6E; r(16) = 0.80, p < 0.05). This result is consistent with our finding that extrasaccadic position tuning can predict pre-saccade activity in a subset of premotor SC units (Fig. 5G & H) and suggests a relationship between extrasaccadic and saccadic motor representations.

### Subsets of premotor SC units specifically encode saccade amplitude and end position during the pre-saccade epoch

Finally, having established that pre-saccade activity in premotor SC neurons is associated with saccade amplitude, start position, and end position (Fig. 4), as well as extrasaccadic eye position (Fig. 5), we asked whether, to what extent, and when neurons exhibit feature-specific (i.e., independent) representation. Because saccade features tend to be correlated with each other (Fig. 7A), we developed an analysis to systematically quantify the explanatory power of any target feature while accounting for other saccade features as well as other potential sources of variance in neural activity, specifically visual stimulus context and recording session time (see Methods).

**Fig. 7.**
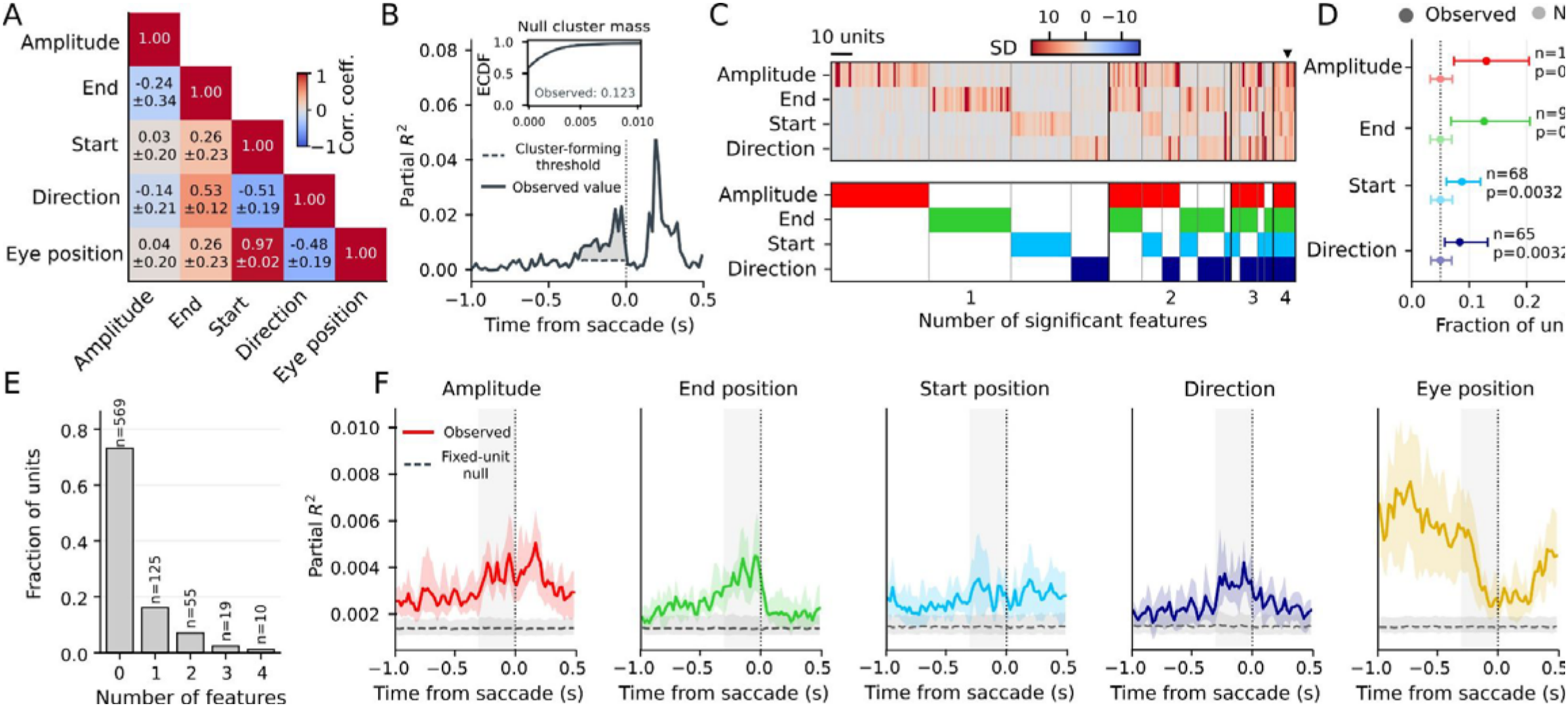
Subsets of premotor SC single units specifically encode saccade amplitude or end position during the pre-saccade epoch. **A.** Heatmap showing the mean and standard deviation of the correlation between all kinematic features across sessions. Eye position is summarized at the trial-level by calculating the mean in the pre-saccade epoch. **B.** Partial R^2^ as a function of time for an example unit that specifically encodes amplitude in the pre-saccade epoch. The dashed line shows the 95th percentile of the null partial R^2^ values in the pre-saccade epoch which were used to identify clusters. The dark gray shaded patch represents the cluster mass for the observed partial R^2^ values. The inset shows the empirical cumulative distribution function (ECDF) for the null distribution of the maximum cluster mass statistic (n=5000 permutations). **C.** Feature-specific encoding across premotor SC units exhibiting at least one significant presaccadic feature-specific association. Top: Standardized maximum pre-saccade cluster mass for each unit and target feature. Bottom: Binary representation of significant feature-specific associations (p < 0.05, permutation test), with colored cells indicating significant associations. Each column corresponds to an individual unit and each row to a target feature. Units are grouped by the number and combination of features for which they exhibited significant associations, with unit ordering preserved across both heatmaps. **D.** Estimated prevalence of premotor SC units exhibiting significant feature-specific encoding for each saccade kinematic feature. Dark markers represent observed prevalence, with error bars indicating 95% confidence intervals estimated by resampling recording sessions with replacement. Light markers represent mean prevalence expected under the null, with error bars spanning the 2.5th to 97.5th percentiles of the empirical null distribution. **E.** Fraction of units exhibiting feature-specific encoding of each number of features. **F.** Mean partial R^2^ for units exhibiting significant feature-specific encoding of each target feature in the pre-saccade epoch, plotted as a function of time. For each target feature, the reduced model included session time, stimulus context, and all non-target features. Solid and dashed lines represent observed and chance-level mean partial R^2^, respectively, averaged across the same set of units. Shaded regions indicate pointwise 95% confidence intervals estimated by resampling recording sessions with replacement; overlap between the mean observed and chance-level R^2^ intervals does not constitute a formal hypothesis test. The gray box denotes the presaccade epoch.

For each unit and target feature, we used a linear model to compute a time-resolved (50 ms time bins from -1 to 0.5 s) partial R^2^ statistic quantifying the proportion of variance in neural activity that could be explained by the target feature after accounting for variance explained by other features and covariates (Fig. 7B). Fig. 7C visualizes the result of a permutation test (see Methods) used to assess each feature-specific association (rows) applied to all units (columns). Note that strong correlations among features can reduce the statistical power of this approach making it difficult to detect feature-specific associations, as correlated features may explain overlapping portions of variance in neural activity. Consequently, the absence of a feature-specific association does not necessarily indicate that the feature is not represented in the unit’s activity, only that the association was not detected.

Across the set of premotor SC units we assessed, the prevalence of significant feature-specific encoding (permutation test, p < 0.05) varied across features (Fig. 7D), but exceeded chance levels of prevalence for all four saccade kinematic features (permutation test; all Holm-adjusted p-values < 0.05). Amplitude and end position encoding were equally prevalent, each occurring in 12.5% of units (amplitude: 95% CI: 6.9-19.8%; end position: 95% CI: 6.7-20.7%). Start position encoding was detected in 9% of units (95% CI: 6.7-11.7%), while direction encoding was least prevalent, occurring in 8.6% of units (95% CI: 5.9-13.6%). Although most units exhibiting significant feature-specific encoding had a significant association with only one feature, some exhibited significant feature-specific associations with multiple features (Fig. 7C and E), consistent with overlapping neural representations of saccade features rather than features being represented by strictly non-overlapping feature-selective populations (i.e., mixed selectivity). Importantly, feature specificity does not imply feature exclusivity: multiple saccade features may each explain a significant proportion of variance in the same unit’s activity that cannot be explained by the remaining features.

Next, we characterized the temporal dynamics of feature-specific encoding. We found that the magnitude of feature-specific encoding of saccade amplitude, end position, and direction increased during the pre-saccade epoch, reaching peak values tens of milliseconds before saccade initiation (Fig. 7F). In contrast, start position encoding exhibited a modest transient increase near the beginning of the pre-saccade epoch, followed by a gradual decline toward saccade initiation. Instantaneous eye position exhibited a similar temporal profile during the pre-saccade epoch, but also showed relatively strong feature-specific encoding at earlier time points. Note that the decrease in partial R^2^ for start position and instantaneous eye position just before the saccade is a consequence of the analysis design, as these predictors become nearly collinear at this point in time, limiting our ability to determine how much variance in neural activity is uniquely explained by each feature.

Taken together, these results indicate that subsets of premotor SC neurons exhibit feature-specific, time-dependent encoding of one or more saccade features, with amplitude and endpoint encoding being the most prevalent feature-specific associations observed in the pre-saccade epoch.

## DISCUSSION

Studies examining SC activity during stereotyped eye movements have established the deep SC as a key node in an interconnected network of brain structures responsible for initiating orienting eye movements (Schiller and Koerner, 1971; Wurtz and Goldberg, 1972; Munoz and Wurtz, 1993; Krauzlis et al., 1997; Bergeron and Guitton, 2000; Hafed et al., 2008; Van Horn et al., 2013). However, how individual neurons encode different types of saccades and other eye movements remains less well-characterized. Our paradigm addressed this gap by eliciting tracking movements and saccades with a range of start and end positions, allowing us to characterize how eye position and distinct features of saccadic eye movements are represented at the level of single-unit activity. We found that the SC is required for normal resetting saccades and unilateral inactivation disrupts the balance of contraversive and ipsiversive saccades, consistent with the role of the SC in specifying saccade direction (Figs. 1, 3). Extracellular recordings in SC revealed mixed representations of saccade amplitude, end position and start position (Fig. 4), consistent with the primate literature (Schiller and Koerner, 1971; Schiller and Stryker, 1972; Wurtz and Goldberg, 1972; Walker et al., 1995; Gandhi and Katnani, 2011), with the latter partially explainable by tuning for extrasaccadic eye position (Figs. 5, 7). Overall, these results are consistent with a conserved oculomotor role for the SC in shifting and stabilizing gaze during natural behavior (Gandhi and Katnani, 2011; Sharp et al., 2025).

A hallmark of SC function is its representation of spatial targets in contralateral space (Horwitz and Newsome, 2001; Gandhi and Katnani, 2011; Krauzlis et al., 2013). Our findings only partially support this idea. First, our inactivation results are largely consistent with previous studies showing that inactivating primate SC reduces the frequency of spontaneous and goal-directed contraversive saccades (Hikosaka and Wurtz, 1985; Lee et al., 1988; Quaia et al., 1998; Hafed et al., 2008). In our study, the strong anticorrelation between the change in contraversive and ipsiversive saccade frequency (Fig. 1F) highlights the competitive interactions between the two SCs in determining saccade direction and spatial choice (Lo and Wang, 2006; Ratcliff et al., 2011; Essig et al., 2021). However, our recordings revealed that the activity of premotor neurons was as likely to be higher preceding ipsiversive as contraversive saccades (Fig. 3B), in contrast with data from primates (Horwitz and Newsome, 2001) and with data from mice making orienting head or body movements (Masullo et al., 2019; Essig et al., 2021). This apparent discrepancy can be resolved by considering how primates and mice orient to spatial targets. While both species achieve shifts in gaze with combined movement of the eyes and head, primates rely primarily on saccades to foveate the target (Sparks, 1988; Land, 1999). Mice, which lack a fovea, primarily orient their body and head to simultaneously align their sense organs (nostrils, whiskers and ears) with the target, while the eyes play a mixed role in shifting gaze and maintaining gaze stability by counteracting the orienting head shift (Meyer et al., 2020; Skyberg and Niell, 2024; Sharp et al., 2025; Sidikpramana et al., 2026). Thus, ipsiversive saccades often occur in the context of contraversive gaze shifts, as captured by the resetting saccades we examine here, particularly in species less likely to shift gaze via saccades alone.

Our paradigm allowed us to examine premotor SC activity during saccadic and tracking eye movements. We found that activity was modulated during tracking, consistent with previous studies (Krauzlis, 2003; Hafed et al., 2008; Van Horn et al., 2013). In addition, we found that activity represented eye position during tracking (Fig. 5B,C) and that unilateral inactivation produced a shift in extrasaccadic eye position (Fig. 6A-C), consistent with extrasaccadic effects of inactivation in primate SC (Hafed et al., 2008; Goffart et al., 2012). Eye position signals have been proposed to contribute to the computation of the saccade vector necessary for visual target acquisition (Mays and Sparks, 1980). The presence of both eye position and saccade amplitude representations among premotor SC neurons (Figs. 4, 7) raises the possibility that the SC itself serves as a neural substrate for this computation; however, these representations may also reflect computations performed elsewhere in the oculomotor system which are then relayed to the SC. Additional studies are needed to determine whether and how the SC contributes to computing saccade vectors.

Future work can build on ours in several ways. First, they can leverage the genetic access to specific premotor and other cell types afforded by the mouse model (Luo et al., 2018; Masullo et al., 2019; Liu et al., 2022), which may be able to explain the diversity in oculomotor function that we observe. For example, a recent study demonstrated that activating SC neurons that project to a specific brainstem motor nucleus generates saccades with stereotyped end positions (Zahler et al., 2023), consistent with a subpopulation in our recordings (Figs. 4, 7). Inhibitory neurons in the deep SC may also contribute to eye movements and other orienting behavior (Essig et al., 2021; Suyama et al., 2026). Second, further examining population-level encoding of eye movements (Fig. 3D) could explain the mixed selectivity we observed at the single-unit level and further our understanding of how neurons work together to specify the features of an upcoming saccade (Cunningham and Yu, 2014; Jagadisan and Gandhi, 2022; Ayar et al., 2023; Heusser et al., 2026). Finally, future studies can extend our paradigm to elicit other forms of eye movements, in concert with orienting head and body movements and vestibular signals (Hoy et al., 2016; Meyer et al., 2020; Skyberg and Niell, 2024; Sharp et al., 2025), to obtain a more complete understanding of how the deep SC coordinates spatial orienting.

## MATERIAL & METHODS

### Animals

Experiments were performed on 14 Gad2-cre mice (Jackson Labs #010802, Bar Harbor, ME). Mice were between 3-7 months of age and both sexes were used. All experiments were conducted in accordance with institutional guidelines with methods and health-related exclusion criteria approved and overseen by the University of Colorado IACUC under Protocol #00115. All mice were housed with standard care in an accredited veterinary facility with free access to food and water. Animals were habituated to handling (1 wk) and the experimental rig (1 wk) prior to experimentation. Animal Research: Reporting In Vivo Experiments (ARRIVE) guidelines were followed and a checklist is provided with the manuscript.

### Visual arena

Animals were head-fixed and habituated to a low-friction rodent-driven belt treadmill (Arnold, 2023) for approximately 1 week preceding experiments. For visual stimulation, mice were placed within an immersive visual arena consisting of an LED projector (LightCrafter 3010 EVM, Texas Instruments, Dallas, TX), a spherical mirror (Edmund Optics, Barrington, NJ), and an acrylic dome painted with projector screen paint (Screen Goo 2.0, Goo Systems, Kingston (Ontario) Canada). The visual arena covers approximately 180 degrees of azimuth and 110 degrees of elevation (Fig. 1A). Images projected onto the interior of the dome were transformed using open-source image-warping software for projecting images onto nonplanar surfaces (PsychoPy), and were presented at 60 frames/s.

### Visual stimuli

Mice were presented with drifting gratings to elicit saccades and grating contrast increments to elicit visual responses. We selected parameters optimal for eliciting saccades via the fast phase of the optokinetic reflex in mice (Kretschmer et al., 2015): spatial frequency = 0.2 cycles/° and velocity = 12 °/s. Sessions were organized into blocks of 60 or 90 s during which the grating appeared, remained static for a 1 s delay, then began to translate left or right. The sequence of blocks was pseudorandom such that motion direction (left vs. right) was equally prevalent but randomly ordered. The baseline contrast of the grating was set to 40%. During the motion of the grating, every 0.5 to 1 s, we incremented the contrast to 100% for 50 ms. A gray screen (contrast = 0%) was presented for 3-5 s between blocks.

### Eye tracking and saccade detection

Video recordings of eye movements were obtained with two FLIR USB3 monochrome cameras (one per eye) acquiring at 150-200 frames/s. The position of the pupil center was tracked offline using open source pose estimation software (DeepLabCut). Saccadic eye movements from previous data collected in this paradigm were mostly conjugate (Hunt et al., 2025), so we only recorded eye position data from a single eye (left) in a subset of these recordings, and only analyzed data from that eye throughout all recordings. To identify saccades, we used the method described in (Hunt et al., 2025). Briefly, putative saccadic eye movements (high-velocity events) were classified as nasal saccades, temporal saccades, or false saccades/noise using a multilayer perceptron classifier (Scikit-learn). Subsequently, the onset and offset of nasal and temporal saccades was identified using a multilayer perceptron regressor (Scikit-learn).

### Unilateral SC inactivation

In 4 mice, a cannula was implanted in the left SC (AP: -3.8, ML: -0.75, DV: -2.0). After baseline sessions were recorded, the mouse remained headfixed on the rig while a tube containing muscimol and connected to an infusion pump (Harvard Apparatus, Holliston, MA) was inserted through the guide cannula. 1000 nl of a muscimol solution (0.35 mg/ml diluted to final volume with saline) was infused into the SC via the internal cannula at a rate of 250 nl/min. The internal cannula was left in the guide for an additional 5 min following infusion to allow the solution to slowly diffuse. The test period began 15 min after the end of the infusion, allowing time to reach peak inactivation. On a random subset of experiments, 1000 nl of saline was infused instead of muscimol as a control. Each animal underwent 7 experiments, including controls.

### Extracellular recordings

In 10 mice, to acquire single-unit activity from the SC, a Neuropixels probe was inserted at a variable angle relative to the dorso-ventral (DV) axis to record extracellular action potentials from multiple layers of the SC. Neural data acquisition was controlled with open-source software (Open Ephys). On the day before the first recording, a craniotomy (and durotomy) ∼3 mm in diameter was made immediately above the electrode insertion target. Each animal underwent 1-3 experiments.

For recordings acquired using Neuropixels 1.0 probes (n = 5), craniotomies were performed at an anterior-posterior (AP) coordinate of -4.71 ± 0.58 mm and a medial-lateral (ML) coordinate of 1.34 ± 0.23 mm relative to bregma, with positive values along the ML axis representing the right side of the animal. Probes were inserted at an angle of 68.62 ± 5.22° relative to the horizontal plane (defined by the AP and ML axes) and advanced to a depth of 2.97 ± 0.67 mm along the insertion axis. For recordings acquired using Neuropixels 2.0 probes (n = 8), craniotomies were performed at an AP coordinate of -4.0 ± 1 mm and an ML coordinate of 0.90 ± 0.4 mm relative to bregma. Probes were inserted at an angle of 86.88 ± 8.27° relative to the horizontal plane (approximately vertical) and advanced to a depth of 2.34 ± 0.21 mm along the insertion axis. All coordinate values are reported as mean ± 1 standard deviation.

Immediately before recordings, animals were lightly anesthetized with isoflurane (1-2%), and the craniotomies were cleared of tissue regrowth. Using a micromanipulator (New Scale Tech, Victor, NY) or stereotaxic arm, the electrode was inserted into the brain. We waited 15-30 min after inserting the electrode before starting the recordings to minimize electrode drift. Between recordings, the craniotomies were sealed with silicone (Kwiksil, WPI, Sarasota, FL). On the day of the final recording for each animal, the electrode was coated in fluorescent dye, DiI or DiO (Invitrogen, Thermo Fisher Scientific, Waltham, MA), immediately before insertion. Electrode placement within the SC was confirmed histologically (Fig. 2A).

### Statistical rigor

Sample sizes were determined based on power analyses and previous similar experiments. Our experimental design did not include separate treatment and control cohorts so no randomization or blinding was required. Whether the data was paired or independent was considered when selecting appropriate statistical tests, which did not make underlying assumptions of data structure (i.e. permutation tests, Pearson’s R), had sufficient sample size to fall under the Central Limit Theorem, or were established to be normally distributed by the Shapiro-Wilk test. Alternatives (i.e., Welch’s t-test) were used when assumptions were not met. Data were not analyzed by sex as no sex differences have been reported in the brain area and behaviors studied.

### Unit filtering and classification

We used Kilosort 2.0, 2.5, 3.0 or 4.0 to automatically sort extracellular spikes into single- and multi-unit clusters. We used open-source spike-sorting software (Phy) to manually curate the automatic spike-sorting results, focusing on merging partial single units judged to have been erroneously split by Kilosort and ensuring quality control by recategorizing single-units as noise or multi-unit activity based on firing rate over the entire recording, spike waveform shape, and interspike interval distributions. For each unit we used the ecephys Python package to compute several commonly used session-level spike-sorting quality metrics: firing rate, amplitude cutoff, and refractory period violation rate (Siegle et al., 2021, Buccino et al., 2026)

The anatomical locations of units were estimated using the stereotaxic electrode insertion parameters, electrophysiological estimates of unit position along the probe, and the Needles mouse brain atlas (Wang et al., 2020) via the iblatlas Python package. For each recording, the electrode insertion trajectory was reconstructed from the stereotaxic coordinates of the insertion point, insertion angle, and insertion depth, with the DV coordinate of the pial entry point estimated from the dorsal boundary of annotated brain tissue in the Needles atlas at the corresponding AP and ML insertion coordinates. The position of each unit along the electrode was estimated from Kilosort spike-sorting outputs by calculating the waveform-energy-weighted depth of each spike template across recording sites and subsequently taking the median template-derived depth across spikes assigned to each unit. For Neuropixels 2.0 probes, unit localization additionally accounted for the physical positions of individual shanks. Unit positions were then projected onto the reconstructed insertion trajectories, transformed into atlas coordinates, and assigned anatomical labels. To quantify uncertainty in these estimates, we performed Monte Carlo simulations (2,000 iterations per unit) that incorporated uncertainty in the bregma-lambda distance (SD = 0.2 mm), skull pitch (SD = 3°), and session-level electrode positioning (SD = 100 µm). For each iteration, unit positions were perturbed according to these sources of uncertainty and reassigned to anatomical structures. Anatomical localization confidence was defined as the proportion of simulations that resulted in assignment to the target brain structure. Units were required to be assigned to the superior colliculus (SC), defined as having the highest anatomical localization confidence for the SC (out of the 4 brain structures assessed: visual cortex, periaqueductal gray, hippocampus, and SC), with a minimum confidence of 0.25.

We included only units that satisfied criteria for spike-sorting quality, anatomical localization, and premotor modulation. Specifically, units were required to have a firing rate >0.2 spikes/s, an amplitude cutoff <0.10, and a refractory period violation rate <0.50. Finally, units were required to exhibit significant premotor modulation (p ≤ 0.05), as determined by the Zenith of Event-based Time-locked Anomalies (ZETA) test (Montijn et al., 2021) test. Only units satisfying all three criteria were included in data analyses. For a subset of analyses (Figs. 2-5), we also calculated a signal-to-noise ratio (SNR)-based presence metric for each unit separately within each quarter of the recording. For these analyses, only events occurring during quarters in which the unit’s SNR-based presence metric exceeded 1.25 were considered for analysis. Finally, preference based analyses required a unit to be present during at least 25 events of each type with a firing rate >2Hz in at least one type. The varying exclusion criteria for each analysis account for different numbers of units considered in distinct analyses.

### Extrasaccadic position tuning

To explore whether units represented eye position in addition to saccade features, we assessed the relationship between extrasaccadic eye position and single-unit activity (Fig. 5). First, given the large number of eye position measurements (∼100,000 per recording) and their temporal autocorrelation, we randomly subsampled (without replacement) 1344.30 ± 489.37 (mean ± SD) eye position measurements per recording session. Specifically, we iteratively selected a random timestamp and determined whether the surrounding 600 ms window (±300 ms) overlapped with any presaccadic or perisaccadic epoch. If no overlap occurred, we retained the instantaneous eye position at that timestamp and excluded all timestamps within the surrounding 600 ms window from subsequent sampling. For each unit, we calculated the mean firing rate during the 300 ms preceding each sampled timestamp, consistent with the duration of the pre-saccade epoch used in our analyses of presaccadic activity (e.g., Fig. 4).

We then fit a line to firing rates plotted as a function of eye position. We used the slope of the fitted line to quantify the direction and magnitude of the association between eye position and firing rate. Statistical significance was assessed using a permutation test of the null hypothesis that there was no linear association between eye position and firing rate. Units exhibiting significant associations (p < 0.05) were considered tuned to extrasaccadic eye position.

### Predictions of pre-saccade activity from feature-matched extrasaccadic activity

For a single unit and single saccade, pre-saccade firing rate was computed. From an array that consisted of 1344.30 ± 489.37 eye positions randomly sampled from the extrasaccadic periods of the recording, all eye positions within 1 pixel value of the start position of the given saccade were considered. The firing rate of the unit in the 300 ms period preceding each sampled eye position was averaged across positions to obtain an average extrasaccadic firing rate for this position. This value was then adjusted by the difference of this unit’s average presaccadic firing rate and baseline firing rate (during epochs with no saccades or visual stimulus), to account for the elevated pre-saccade activity that defined premotor units, to obtain the “predicted” firing rate for this saccade, based on start position. Two predicted firing rates were made for every saccade, based on matching the start and end positions. Across all trials, two correlation values (Pearson’s R), for matched start and end positions, were computed for the actual vs. predicted firing rates for each unit. These correlations indicated the extent to which saccadic activity could be predicted by extrasaccadic activity.

### Inactivation-induced changes in extrasaccadic eye position and saccade start and end position

For each inactivation session, the average eye position during the baseline period was computed, subtracted from every eye position during the test period, and normalized to the standard deviation. We summarized eye position shifts by taking the average of the resulting shifted distribution. The same method was employed to quantify changes in start and end position: the average start or end position was computed during the baseline period and subtracted from the distribution of start or end positions during the test period. Finally, the average change in eye position was plotted against the average start and end position changes, separately for each direction, and the correlation between the two was computed (Pearson’s R).

### Permutation-based inference of saccade feature encoding

Statistical significance of feature-specific associations between saccade features and neural activity were assessed using the Freedman-Lane permutation procedure (Winkler et al., 2014). For each test, we fit a “reduced” linear regression model (ordinary least squares) excluding the target feature and a “full” model including the target feature. To generate a null distribution, residuals from the reduced model were randomly permuted within stimulus condition strata: ipsiversive grating motion, contraversive grating motion, or no grating. Permuted residuals were added to the predicted values from the reduced model, and the reduced and full models were refit using this surrogate target. The strength of the association between the target feature and neural activity was quantified using the partial R^2^ statistic, calculated as:

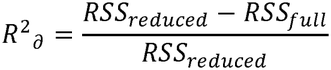

where RSS denotes the residual sum of squares of the respective model (indicated in subscript). Partial R² represents the proportion of variance in neural activity not explained by the predictors in the reduced model that is subsequently explained by inclusion of the target feature.

For the analyses in Fig. 7, regression models were fit independently for each 50 ms time bin, with reduced models containing both baseline nuisance variables (stimulus context and session time) and all other non-target saccade features. For each feature, 5,000 permutations were performed, with identical trial permutations applied across time bins and simultaneously recorded units to preserve temporal and inter-unit dependencies. The test statistic was the maximum cluster mass within the pre-saccade epoch, with clusters defined as contiguous time bins in which partial R^2^ exceeded the 95th percentile of its bin-specific null distribution. Cluster mass was calculated by summing the excess partial R^2^ above the corresponding thresholds across all time bins within each cluster. Maximum cluster mass was calculated for both the observed and surrogate partial R^2^ curves using the same cluster-forming thresholds. Statistical significance was determined by comparing the observed maximum cluster mass against its corresponding null distribution of maximum cluster mass. For each feature, p-values were not adjusted for multiple comparisons across units as our objective was to assess whether the prevalence of nominally significant associations exceeded chance expectations (i.e., assuming tests are well-calibrated, approximately 5% of units would be expected to exhibit significant associations under the null hypothesis at α = 0.05).

To determine whether the prevalence of significant feature-specific associations exceeded what would be expected by chance (Fig. 7D), we constructed a null distribution of the prevalence point estimate for each target feature. For each permutation, surrogate p-values were calculated by comparing the surrogate maximum cluster mass for each unit against its corresponding null distribution. Surrogate prevalence was then calculated as the proportion of units with surrogate p-values less than 0.05. Observed prevalence was compared against the resulting null distribution of prevalence using a one-sided permutation test. Population-level p-values were adjusted for multiple comparisons across the four saccade kinematic features using Holm’s procedure.

## ACKNOWLEDGEMENTS

We thank Ryan Mettetal and Andrew Scallon in the Neural Engineering Core for machining and engineering support. Light microscopy was performed at the University of Colorado Anschutz Medical Campus Advanced Light Microscopy Core and engineering support was provided by the University of Colorado Optogenetics and Neural Engineering Core and The Innovation and Design for Experimentation and Analysis Core. All cores are supported by the University of Colorado NeuroTechnology Center.

## AUTHOR CONTRIBUTIONS

Conceptualization, J.B.H, A.B., G.F., and A.P.-P.; Software, J.B.H., R.W., and M.H.; Formal analysis, A.B. and J.B.H.; Investigation, A.B., J.B.H. N.F., L.F., C.M.; Data curation, A.B. and J.B.H..; Methodology, J.B.H., N.F., L.L., R.W., M.H., and A.P.P.; Visualization, A.B., J.B.H., and N.F.; Writing -Original draft, A.B., J.B.H., and G.F.; Writing -Review and editing, A.B., J.B.H., L.L., G.F., and A.P.-P.; Funding acquisition, J.B.H., A.B., G.F., and A.P.-P., Supervision, G.F. and A.P.-P.

## RESOURCE AVAILABILITY

Further information and requests for resources should be directed to and will be fulfilled by the lead contact, Gidon Felsen.

## Materials availability

This study did not generate new unique reagents.

## Data and code availability

Electrophysiological and inactivation data reported in this paper will be publicly available on Dryad. Inactivation data (Fig. 1 & 6) is organized by date as .zip files with an information file to navigate and electrophysiology data (Fig 2, 3, 4, 5, & 7) is organized by date as .hdf files with the “ephys” prefix. All original code and code reused from Hunt et. al., 2025 is on Github at https://github.com/annabuteau88 and https://github.com/felsenlab and is publicly available as of the date of publication.

